# Rational design of a multi-antigen ChAdOx2 influenza A virus vaccine: co-expression of two neuraminidase proteins with matrix protein 1 elicits cellular and humoral immunity in mice

**DOI:** 10.64898/2026.11.27.769651

**Authors:** Matěj Hlaváč, Barbara Dema, Marta Ulaszewska, Roo Bhasin, Daniel M. Jones, Susan J. Morris, Sarah C. Gilbert

## Abstract

**Background:** The protective immunity elicited by current seasonal influenza vaccines is directed principally against haemagglutinin, which undergoes frequent antigenic drift and necessitates annual review of vaccine composition. Adenoviral-vectored vaccines encoding neuraminidase and the conserved nucleoprotein (NP) and matrix protein 1 (M1) antigens have previously shown strong immunogenicity and protection in a porcine influenza model. Building on this, the present study aimed to design a trivalent vaccine co-expressing M1 together with two neuraminidase subtypes (NA1 and NA2) within the packaging constraints of a first-generation adenoviral vector.

**Methods:** Bivalent and trivalent constructs were generated using a replication-deficient chimpanzee adenoviral vector backbone (ChAdOx2), encoding the M1 and two neuraminidases in either a single tricistronic cassette or across two independent genomic loci (dual-cassette design). Antigen expression was assessed by Western blot and densitometry in transduced cells. The lead trivalent construct was evaluated in BALB/c mice alongside two bivalent vaccines (encoding M1 and a single NA) and a negative control, using a single intramuscular dose. Antigen-specific cellular and humoral immunity was measured by interferon-gamma ELISpot and endpoint IgG ELISA four weeks post-immunisation.

**Results:** The dual cassette trivalent vector provided improved M1 expression compared to the single-cassette trivalent design, while maintaining strong expression of both neuraminidases. In mice, the dual-cassette trivalent vaccine elicited NA2 and M1 responses comparable to or exceeding the corresponding bivalent vaccines in both cellular and humoral compartments, alongside detectable, albeit lowered, NA1-specific immunity.

**Conclusions:** A single-dose trivalent adenoviral vaccine encoding two neuraminidase subtypes and M1 can be engineered through dual-locus antigen distribution and drives multi-antigen immunity in mice. The trivalent vaccine, alongside its bivalent comparators, will now be evaluated for immunogenicity and efficacy in a porcine influenza challenge model.

## Introduction

Annually, influenza A infects over a billion people globally with 3-5 million of those cases resulting in hospitalisation and 290,000 to 650,000 influenza-related deaths (1). In addition to seasonal influenza, there is a continued threat of a pandemic from swine or avian influenza A viruses. Of recent concern are reports of avian influenza A virus H5N1 in dairy cattle, in the US in 2024 and which continues to circulate (2, 3). In humans, annual vaccination remains the most effective protection against this highly transmissible pathogen. However, despite worldwide vaccination programs, seasonal influenza continues to cause significant morbidity, mortality, economic and social disruption. Currently licensed influenza vaccines are primarily trivalent formulations containing live attenuated or inactivated influenza A viruses of subtype H3N2 and H1N1 and an influenza B virus. The effectiveness of these vaccines varies according to season, age group, health status and, for influenza A virus protection, is dependent on the inclusion of haemagglutinin (HA) antigens from influenza A viruses which closely match circulating strains. However, HA undergoes frequent antigenic drift, necessitating annual review of vaccine composition and potentially lower protection in drift years (4, 5). Egg- and cell-based manufacture require longer vaccine manufacturing lead times that are incompatible with responding rapidly to changes in circulating strains, or critically, to the emergence of a pandemic strain. Therefore, replacing the seasonal vaccine with a broadly protective influenza vaccine is the driving force behind new influenza vaccine designs. Such a vaccine should protect against seasonal influenza A infections, but also novel pandemic viruses.

Although the major surface glycoprotein, HA, is the dominant influenza A virus antigen, a second viral surface protein, Neuraminidase (NA) also provides protection, with anti-NA antibodies recognised as a correlate of protection (6). NA drifts independently of, and more slowly than HA and carries more conserved epitopes across subtypes (7–9). The addition of NA to the composition of Influenza vaccines increases cross protection and reduces the dependence on frequent compositional changes (10, 11). Other vaccine targets are the Nucleoprotein (NP) and Matrix protein 1 (M1) both of which are highly conserved across various influenza A virus strains, providing broader, universal protection against Influenza A viruses (12, 13).

Adenoviral vectored vaccines, which have a good safety profile and elicit a robust cellular and modest humoral immune response, offer advantages over current inactivated or recombinant HA vaccines because they are produced via an established egg-free manufacturing pipeline and regulatory framework at a low price-per-dose. Additionally, simian adenoviral vectored vaccines, such as ChAdOx1 (derived from Chimpanzee adenovirus Y25) and ChAdOx2 (derived from chimpanzee adenovirus 68), developed at the University of Oxford, circumvent the naturally existing immunity to human Adenovirus derived vectors. The considerable practical advantages of the platform are well-suited both to addressing neglected diseases in low-income settings and to mounting rapid responses against emerging pathogens (14). This latter capacity was demonstrated during the COVID-19 pandemic, when the chimpanzee adenovirus-vectored ChAdOx1 nCoV-19 vaccine (developed as AZD1222; marketed as Vaxzevria® and Covishield®) was developed and deployed at scale on an unprecedented timescale, with billions of doses manufactured worldwide (15). Current adenovirus-vectored vaccines are derived from first generation vectors which are replication deficient due to the deletion of E1 and E3 regions within the virus genome, allowing the insertion of approximately 8kbp of transgene sequence (14). Simultaneously, this payload constraint represents a drawback of adenoviral vectors and therefore, careful consideration of antigen sequences and accompanying regulatory sequences (promoters and polyA sequence) is paramount to achieving an effective adenoviral vaccine, especially when targeting multiple antigens as described in this study (14).

Previously, we have shown that heterologous prime boost vaccination with ChAdOx1 and Modified Ankara Virus (MVA) expressing NP and M1 boosts pre-existing NP and M1 specific T-cells in humans, both in young and older adults following intramuscular vaccination (16). Furthermore, we have used the replication deficient ChAdOx2 adenoviral vector platform to show, in a porcine model, that expression of swine influenza A virus NP, M1 or a NPM1 fusion protein provides protection following H3N2 influenza A virus challenge in pigs that were pre-exposed to influenza A virus H1N1 (17, 18). Addition of swine NA subtype 2 (NA2) to the vaccine composition also led to a significant reduction in viral shedding and lung pathology following homologous challenge in pigs pre-exposed to H1N1 (17, 18). Although differences were observed between routes of administration, together these 3 antigens elicited strong immune responses and conferred protection upon challenge, inducing both T cell responses and anti-NA antibodies, thereby broadening the overall immune response (17, 18).

Here we describe the design, development and initial preclinical immunogenicity assessment of a new trivalent vaccine containing human influenza A virus NA subtype 1 (NA1) and NA subtype 2 (NA2) alongside swine M1. Although a previous study showed that immunisation of pigs with either NP, M1 or NPM1 provided protection, the protective efficacy provided by M1 alone was equal to that of NP or NPM1 despite only a cellular, and no humoral response, being observed. This suggests that NP is functionally redundant alongside M1 (19). Removal of the NP antigen in this and future vaccine designs increases coding capacity for other relevant antigens whilst remaining within the overall transgene coding constraints of first-generation adenoviral vectors (20).

NA1 and NA2 sequences used in this study were representative human influenza NA sequences selected to maximise antigenic breadth across circulating variants and to allow future immunogenicity and efficacy evaluation in a porcine model. Different expression cassettes were designed to test functional expression stoichiometry with the consideration that the two NA antigens should be expressed at sufficient and equal levels to drive a balanced humoral immune response against both subtypes whilst retaining M1 expression at a level adequate for cellular immunogenicity. By combining neuraminidases from the two dominant circulating influenza A subtypes, H3N2 and H1N1, with a conserved internal antigen, this design is intended to broaden immune coverage and reduce the dependence on frequent strain matching. Establishing whether this translates into cross-protective efficacy is the objective of planned challenge studies in the porcine influenza model, in which the antecedent ChAdOx2 vaccines were shown to be protective.

## Methods

### Vaccine antigens

The trivalent vaccines were designed to co-express two influenza A virus neuraminidases (NA1 and NA2) together with the conserved matrix protein 1 (M1). The NA1 coding sequence (CDS) corresponded to A/human/Sydney/890/2023 (H1N1) (GenBank accession number EPI_ISL_18485027) and the NA2 CDS to A/human/Netherlands/00916/2023 (H3N2 (GenBank accession number EPI_ISL_17177036); both represent human influenza NA sequences of the dominant circulating subtypes, H1N1 and H3N2, and were human codon optimised with consecutive runs of bases avoided where possible. The M1 CDS, derived from A/swine/England/1353/2009 (H1N1) as previously described (17–19), was swine codon optimised with consecutive runs of bases avoided where possible. All antigen sequences were synthesised de novo by Twist Bioscience (South San Francisco, CA, USA).

### Construction of the ChAdOx2 Bi-DEST dual-locus backbone

ChAdOx2 is a replication-deficient, E1/E3-deleted adenoviral vector derived from ChAd68, carrying a modified E4 region that increases viral yield in complementing cell lines (21). A dual-locus destination backbone (ChAdOx2 Bi-DEST, Figure 1A) was generated to permit insertion of two independent expression cassettes at separate genomic loci, adapting the previously described ChAdOx1 Bi-DEST system (22). The backbone carries two Gateway®-compatible destination (DEST) modules: an E1 module (ccdB negative-selection gene and kanamycin-resistance marker, flanked by attR1/attR2) positioned within the deleted E1 region downstream of the packaging signal (ψ) and transcribed rightward, and an E4 module (ccdB and ampicillin-resistance marker, flanked by attR3/attR4) positioned upstream of the E4 transcription unit, adjacent to the right inverted terminal repeat (R-ITR), and transcribed leftward. A ChAdOx2-GFP bacterial artificial chromosome (BAC) carrying a unique SwaI site 6 bp downstream of the R-ITR (generated in-house) served as the cloning template. In the first step, the E1 GFP expression cassette (flanked by AsiSI sites) was excised by restriction digestion and replaced with the E1 DEST module, PCR-amplified from the ChAdOx1 Bi-DEST template using primers bearing flanking homology arms and joined by NEBuilder® HiFi DNA Assembly (New England Biolabs, Ipswich, MA, USA); the product was propagated in One Shot™ ccdB Survival™ 2 T1R E. coli (Invitrogen, Waltham, MA, USA) and selected on kanamycin and chloramphenicol, yielding the ChAdOx2 Mono-DEST SwaI intermediate. In the second step, the E4 DEST module was amplified from the same template and inserted into the SwaI site by HiFi assembly, with clones selected on kanamycin, chloramphenicol and ampicillin to confirm retention of both modules. Backbone integrity and module orientation were confirmed by whole-plasmid Nanopore sequencing (Source Bioscience, Cambridge, UK).

**Figure 1.**
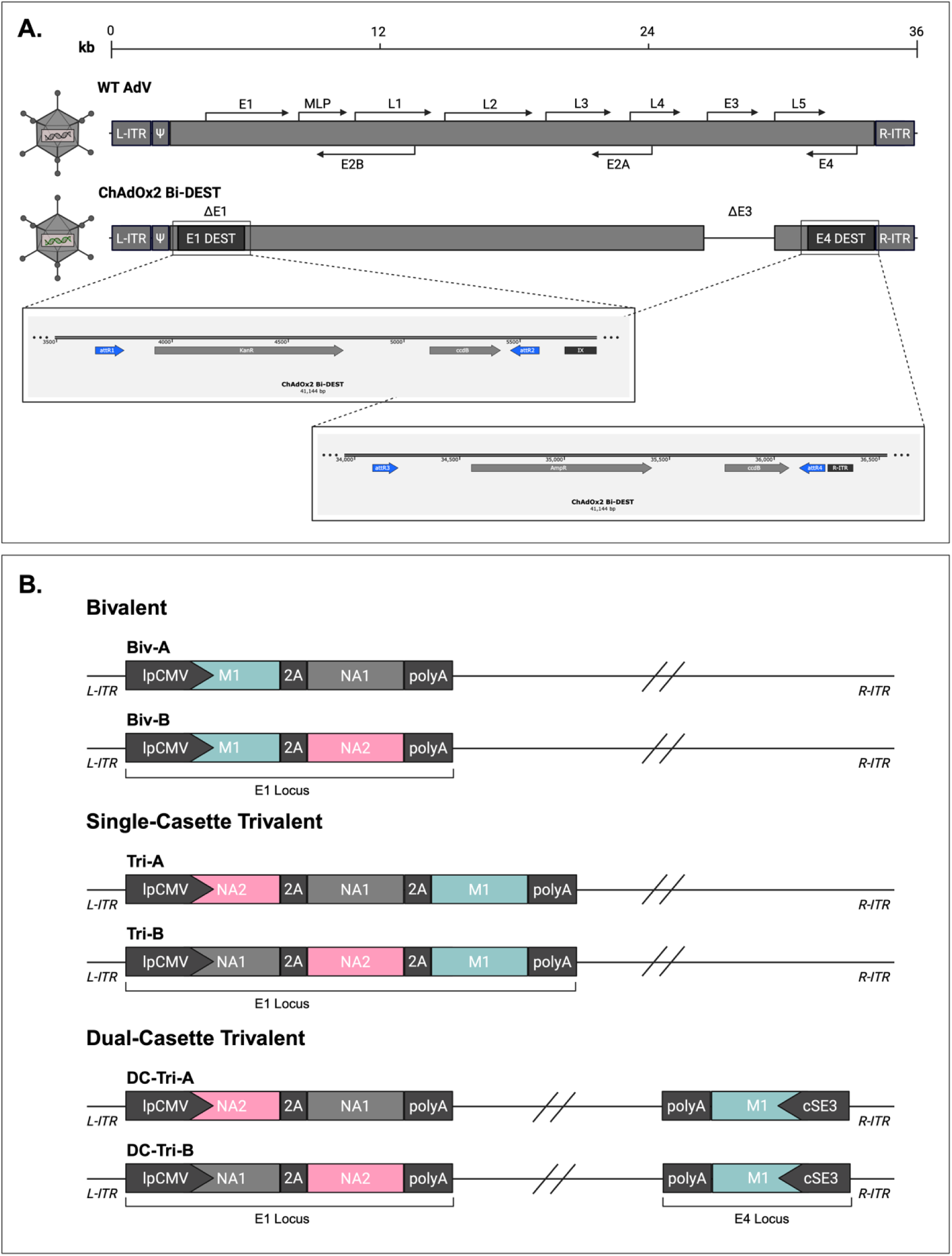
ChAdOx2 Bi-DEST platform and the bivalent and trivalent influenza A virus vaccine construct panel. **(A)** Schematic of the replication-deficient ChAdOx2 Bi-DEST vector relative to the wild-type adenovirus (WT AdV) genome. The Bi-DEST backbone carries deletions of the E1 and E3 regions (ΔE1, ΔE3) and two Gateway®-compatible destination (DEST) modules. The E1 DEST module is positioned downstream of the packaging signal (ψ) within the deleted E1 locus and is transcribed rightward; the E4 DEST module is inserted adjacent to the right inverted terminal repeat (R-ITR), upstream of the E4 transcription unit, and is transcribed leftward. The two modules are convergently oriented and separated by the intervening viral backbone. **(B)** Linear schematics of the bivalent and trivalent ChAdOx2 constructs, shown between the left and right inverted terminal repeats (L-ITR, R-ITR). Bivalent constructs Biv-A and Biv-B express M1-2A-NA1 or M1-2A-NA2, respectively, from a single bicistronic cassette at the E1 locus under the lpCMV promoter. Single-cassette trivalent constructs express all three antigens from one tricistronic E1 cassette under lpCMV, with the coding sequences separated by two distinct 2A peptides; both neuraminidase orderings are shown: Tri-A (NA2-NA1-M1) and Tri-B (NA1-NA2-M1). Dual-cassette trivalent constructs express a bicistronic neuraminidase cassette at the E1 locus under lpCMV and M1 from an independent cassette at the E4 locus under the compact semi-synthetic cSE3 promoter; both neuraminidase orderings are shown: DC-Tri-A (NA2-NA1 / M1) and DC-Tri-B (NA1-NA2 / M1). Constructs where NA1 was placed in the proximal position (Tri-B and DC-Tri-B) could not be stably propagated and are shown for completeness only. 2A, ribosomal-skipping peptide (MP2A, modified porcine teschovirus-1 2A; MT2A, modified Thosea asigna virus 2A in single-cassette tricistronic constructs); polyA, polyadenylation signal (bGH at E1; SV40 at E4). Created in https://BioRender.com.

### Expression cassettes and vector generation

Antigen-expression cassettes were assembled in Gateway® entry (pENTRY) plasmids flanked by attL1/attL2 (for the E1 locus) or attL3/attL4 (for the E4 locus). E1 cassettes used the long CMV promoter with intron A (lpCMV) (23), and a bovine growth hormone (bGH) polyadenylation signal, with coding sequences separated by ribosomal-skipping 2A peptides. The foot-and-mouth disease virus 2A (F2A) used in earlier bivalent constructs (18, 24), was replaced with a modified porcine teschovirus-1 2A (MP2A) incorporating an N-terminal Gly-Ser-Gly (GSG) linker to promote efficient skipping; the single-cassette trivalent E1 design additionally incorporated a modified Thosea asigna virus 2A (MT2A), containing the same GSG-linker, between the second and third CDS, giving the arrangement NA2-MP2A-NA1-MT2A-M1. E4 cassettes expressed a single antigen under the control of the compact semi-synthetic cSE3 promoter (25), and an SV40 polyadenylation signal. Cassettes were assembled by appending the requisite 2A and homology-arm sequences to PCR-amplified fragments and joining them with NEBuilder® HiFi (New England Biolabs); all constructs were propagated in NEB® Stable E. coli (New England Biolabs) and verified by Sanger and whole-plasmid Nanopore sequencing (Source Bioscience, UK). Trivalent constructs with NA1 in the first position of the polycistronic cassette (e.g. NA1-MP2A-NA2) could not be stably propagated and exhibited recurrent deletions within the NA2 CDS. They were therefore unavailable for any downstream work. Verified pENTRY plasmids were recombined into the ChAdOx2 Mono-DEST (E1 only) or Bi-DEST (E1 and E4) destination backbones using Gateway® LR Clonase™ II (Invitrogen). Resulting viral vector compositions are shown in Figure 1B. Vectors were rescued, amplified, and purified using T-REx™-293 cells (Invitrogen) according to established protocols (26). For mouse immunisations, vaccine vectors were manufactured by the Viral Vector Core Facility (Pandemic Sciences Institute, University of Oxford). For all constructs, viral titres were determined via a standardised adenovirus hexon immunotitration assay, providing final virus concentrations in infectious units per millilitre (IU/mL) (26).

### Western blot and densitometry

A549 cells (ATCC, Manassas, VA, USA; CRM-CCL-185) were transduced with each vector at a multiplicity of infection (MOI) of 50 and harvested 48 h post-transduction. Cells were lysed in RIPA buffer supplemented with Halt™ protease inhibitor cocktail (Thermo Fisher Scientific, Waltham, MA, USA); total protein was quantified by bicinchoninic acid (BCA) assay (Invitrogen) and normalised to ensure equivalent loading. Lysates were denatured in Laemmli buffer containing 100 mM dithiothreitol (95 °C, 10 min), resolved on 4–15% Mini-PROTEAN® TGX™ gels (Bio-Rad, Hercules, CA, USA) under reducing conditions alongside Precision Plus Protein™ Kaleidoscope™ Prestained Standards (10–250 kDa; Bio-Rad), and transferred to PVDF membranes using the Trans-Blot® Turbo™ system (Bio-Rad). Separate gels and membranes were used to detect NA1, NA2, M1 and the adenoviral DNA-binding protein (DBP; a control for equivalent viral input). Blocking and antibody incubations were automated on the iBind™ system (Invitrogen). Primary antibodies were anti-NA1 (rabbit monoclonal, Abcam, Cambridge, UK; ab308340, 1:2500), anti-NA2 (rabbit polyclonal, Bio-Techne, Minneapolis, MN, USA; NBP3-12723, 1:1000), anti-M1 (rabbit monoclonal, Abcam ab308354, 1:5000) and anti-DBP (rabbit polyclonal, CUSABIO, Houston, TX, USA; CSB-PA365892ZA01HIL, 1:2000), detected with HRP-conjugated goat anti-rabbit IgG (Invitrogen 31460, 1:10,000) or goat anti-mouse IgG (Invitrogen 31430, 1:5000). Blots were developed with Clarity™ Western ECL substrate (Bio-Rad) and imaged on a ChemiDoc™ MP system (Bio-Rad). Band intensities were quantified in Fiji (ImageJ) and normalised to the DBP loading control to give relative antigen abundance.

### Mice and immunisation

Female BALB/cOlaHsd mice (6–8 weeks; Envigo RMS UK Ltd, Leicestershire, UK) were housed under specific-pathogen-free conditions in individually ventilated cages on a 13:11 h light–dark cycle. After at least one week of acclimatisation, mice were randomly allocated into groups of five (except ChAdOx2-GFP control, where n = 3) and immunised once intramuscularly with 1 × 10⁸ IU of vector in a 50 µL volume into the tibialis muscle of the left hind leg under vaporised isoflurane anaesthesia. The dose was based on previously established protocols (25). In accordance with the 3Rs principle of reduction, cohort sizes were determined through statistical power calculation based on previously published effect sizes (25). Procedures were performed under the UK Animals (Scientific Procedures) Act 1986 under project licence PP2352929, granted by the UK Home Office following ethical review by the University of Oxford Animal Welfare and Ethical Review Board (AWERB), and adhered to the ARRIVE guidelines and the principles of the 3Rs (27). All animals were euthanised four weeks after the prime immunisation using the approved Schedule 1 method consisting in cardiac bleed exsanguination followed by cervical dislocation. Spleen and serum were collected for subsequent immunological evaluation.

### IFN-γ ELISpot

Influenza virus antigen-specific T-cell responses were quantified using an IFN-γ ELISpot assay. MultiScreen-IP PVDF 96-well plates (Millipore, Burlington, MA, USA; MAIPS4510) were coated overnight at 4 °C with anti-mouse IFN-γ capture antibody (Mabtech, Nacka Strand, Sweden; clone AN18, 5 µg/mL). Plates were then washed and blocked with complete α-minimum essential medium (α-MEM; Gibco, Waltham, MA, USA) supplemented with 10% fetal calf serum (FCS), 100 U/mL penicillin, 100 µg/mL streptomycin, and 4 mM L-glutamine for at least 1 h at room temperature before plating the cells. Single-cell suspensions were prepared from individual spleens by mechanical disruption in phosphate-buffered saline (PBS), followed by filtration through a 70-µm cell strainer (Corning, NY, USA). Erythrocytes were lysed using ammonium-chloride-potassium (ACK) lysis buffer, after which splenocytes were washed, resuspended in complete α-MEM, and counted using a CASY cell counter (OLS OMNI Life Science, Bremen, Germany). Splenocytes (5 × 10^5 cells per well) were added to the coated plates and stimulated with peptide pools of overlapping 15-mer peptides (11-amino acid overlap) spanning the full length of influenza virus neuraminidase 1 (NA1), neuraminidase 2 (NA2), or matrix protein 1 (M1) at a final concentration of 2 µg/mL per peptide. Wells containing complete α-MEM alone served as negative controls, whereas phorbol 12-myristate 13-acetate (PMA) was included as a positive control. Plates were incubated for 18–20 h at 37 °C in a humidified atmosphere containing 5% CO₂. Following incubation, plates were washed with PBS and incubated with biotinylated anti-mouse IFN-γ detection antibody (Mabtech; 1 µg/mL) for 2 h at room temperature, followed by streptavidin-alkaline phosphatase (Mabtech) for 1 h. Spots were developed using the Bio-Rad AP Conjugate Substrate Kit according to the manufacturer’s instructions. Plates were rinsed thoroughly with tap water, air-dried overnight, and spot-forming units (SFU) were quantified using an AID ELISpot Reader and AID ELISpot software (Autoimmun Diagnostika GmbH, Strassberg, Germany).

### Endpoint IgG ELISA

Humoral immune responses were evaluated by enzyme-linked immunosorbent assay (ELISA) to determine antigen-specific IgG endpoint titres. MaxiSorp 96-well ELISA plates (Nunc, Roskilde, Denmark) were coated overnight at 4 °C with 50 µL per well of recombinant NA1 (A/human/Sydney/890/2023, H1N1), NA2 (A/human/Netherlands/00916/2023, H3N2), or M1 (A/swine/England/1353/2009, H1N1) proteins (The Native Antigen Company, Oxford, UK) at 5 µg/mL. Plates were washed six times with PBS containing 0.05% Tween-20 (PBS-T) and blocked with Blocker™ Casein in PBS (Thermo Fisher Scientific) for 1 h at room temperature. Serial dilutions of serum collected four weeks post-immunisation were prepared in Blocker™ Casein and incubated on the antigen-coated plates for 2 h at room temperature. Following washing, bound antibodies were detected using alkaline phosphatase (AP)-conjugated goat anti-mouse IgG (Merck, St. Louis, MO, USA) for 1 h at room temperature. Plates were developed using *p*-nitrophenyl phosphate disodium salt (pNPP) substrate (Merck) in 1× diethanolamine substrate buffer (Thermo Fisher Scientific), prepared with deionized water according to the manufacturer’s instructions. Absorbance was measured at 405 nm using an Agilent BioTek TS 800 microplate reader (Agilent Technologies, Santa Clara, CA, USA). Endpoint antibody titres were determined from the highest serum dilution with an absorbance value above the mean absorbance of the negative samples wells plus three standard deviations. A positive control was used as reaction calibrator to ensure inter-plate consistency. Antibody titres are presented as log₁₀ endpoint-dilution values calculated from the serial dilution series.

### Statistical analysis

Statistical analyses and visualisation were performed in GraphPad Prism (GraphPad Software, Boston, MA, USA; v10.5). Grouped data are presented as mean ± SEM. Normally distributed data were compared by one-way ANOVA with Holm-Šídák’s multiple-comparisons test; where data were not normally distributed, the Kruskal–Wallis test with Dunn’s multiple-comparisons test was used. Exact adjusted p-values are reported.

## Results

### Design of Bi- and Trivalent Vaccine Constructs

Our aim was to design an influenza virus vaccine expressing 3 antigens from a single vector without compromising the expression properties critical to the immunogenic function of each antigen. Specifically, the design objective was to maintain comparable, high-level expression of both neuraminidases, NA1 and NA2, to support balanced humoral immunity against both NA1 and NA2 subtypes, while sustaining expression of M1. In addition, the total size of all antigen-expression cassette insertions must remain within the packaging constraints of the adenoviral genome; vectors exceeding approximately 100% of the wild-type genome length become increasingly prone to instability and rearrangement (20), making efficient use of coding space a central consideration in multi-antigen design. It should be noted that “bivalent” and “trivalent” are used here to denote the number of antigens encoded by a given vector, and not, as in the conventional description of seasonal influenza vaccines, the number of virus strains represented; all constructs described in this study target influenza A virus only and do not include an influenza B component.

Several strategies exist for expressing multiple antigens from a single adenoviral vector. Two or more coding sequences may be joined as a single fusion protein, linked by ribosomal-skipping 2A peptides that yield discrete proteins from one open reading frame, or separated by internal ribosome entry sites (IRES); alternatively, independent expression cassettes, each with its own promoter and polyadenylation signal, may be inserted at one or more genomic loci within the vector. Each approach carries trade-offs between coding economy and expression balance. The choice of regulatory elements is equally consequential: strong promoters such as the long CMV promoter with intron A (lpCMV) (23), drive high expression but occupy a substantial fraction of the available payload space, and the repeated use of identical promoters within a vector introduces regions of sequence homology that can promote recombination during propagation.

Earlier ChAdOx2 influenza vaccines that have been developed co-expressed the nucleoprotein and matrix protein 1 as an NPM1 fusion together with a single neuraminidase (NA2), with the coding sequences separated by a foot-and-mouth disease virus (FMDV) 2A peptide and driven by lpCMV at the E1 locus (17–19). Subsequent work showed that the M1 antigen alone accounts for the protective cellular response, with NP contributing no additional benefit (19), allowing NP to be omitted and its coding space reallocated. The present design builds on this by encoding M1 alongside two neuraminidase subtypes, NA1 and NA2, to broaden humoral coverage to both circulating influenza A subtypes. Encoding three antigens within a single polycistronic cassette, however, risks progressive attenuation of expression along the transcript: successive 2A junctions are subject to imperfect ribosomal skipping and reduced translational reinitiation, disproportionately affecting the most distal coding sequence (28, 29). To determine how best to accommodate three antigens within a single trivalent vector, we compared two architectures: a single tricistronic cassette at E1, in which all three CDSs are expressed from one continuous open reading frame, and a dual-cassette design distributing the antigens across two independent genomic loci, the deleted E1 region and a second site upstream of the E4 region (Figure 1B).

Both neuraminidases in the new design, NA1 (A/human/Sydney/890/2023, H1N1) and NA2 (A/human/Netherlands/00916/2023, H3N2), were selected to be representative of current circulating subtypes, replacing the porcine-origin NA2 sequence (A/swine/Ohio/A01354299/2017, H3N2) used in the earlier ChAdOx2-NPM1-NA2 (17–19). The conserved M1 coding sequence, derived from A/swine/England/1353/2009, was retained from those constructs. The decision to retain the M1 sequence unchanged, rather than updating it to a human-derived sequence alongside the neuraminidases, reflects the high degree of conservation of this antigen across influenza A subtypes. The M1 protein encoded here shares 97.6% amino acid identity with the M1 of the H1N1 strain in the current seasonal vaccine (A/Missouri/11/2025) and 92.5% identity with that of the current H3N2 vaccine strains (A/Darwin/1454/2025, A/Sydney/1359/2024, A/Singapore/GP20238/2024).

At the E1 locus, the foot-and-mouth disease virus 2A peptide (F2A) of the parental design was replaced with a modified Porcine teschovirus-1 2A peptide (MP2A), engineered to incorporate an N-terminal Gly-Ser-Gly (GSG) linker to promote efficient ribosomal skipping (28, 29). In the trivalent design, in which three antigens (NA2, NA1, M1) were expressed from a single E1 cassette, a second 2A peptide derived from Thosea asigna virus, similarly modified with a GSG linker (MT2A), was inserted between the second and third CDSs, yielding the arrangement NA2-MP2A-NA1-MT2A-M1. Both 2A elements were selected based on published data demonstrating enhanced skipping efficiency and reduced translational interference relative to unmodified F2A sequences (28). For antigen expression from the E4 locus, separate cassettes were constructed comprising a single antigen CDS under the control of the compact semi-synthetic cSE3 promoter (25), terminated by an SV40 polyadenylation signal. The cSE3 promoter was chosen in preference to a second lpCMV for two reasons. First, its divergent sequence composition relative to lpCMV minimises intra-vector promoter homology between the E1 and E4 cassettes, reducing the risk of homologous recombination during viral amplification. Second, at approximately one-fifth the size of lpCMV (25), cSE3 conserves genomic payload: substituting a second lpCMV at the E4 locus would have expanded the trivalent genome to approximately 103% of wild-type ChAdOx2 length, exceeding the practical upper genome packaging and thus stability threshold for first-generation adenoviral vectors (20), whereas the cSE3-containing design was maintained at approximately 99% of wild-type length.

The resulting panel (Figure 1B) comprised two bivalent constructs, Biv-A (M1-NA1) and Biv-B (M1-NA2), the single-cassette tricistronic trivalent Tri-A (NA2-NA1-M1), and the dual-cassette trivalent DC-Tri-A (NA2-NA1 / M1), in which the two neuraminidases were encoded at E1 and M1 at E4 (Figure 1B). Both neuraminidase placements are depicted for completeness; however, constructs encompassing the NA1-MP2A-NA2 and the corresponding single-cassette NA1-MP2A-NA2-MT2A-M1 configurations consistently exhibited instability during bacterial propagation, characterised by recurrent deletions within the NA2 CDS, and were therefore discarded. Reversing the order to place NA2 upstream of NA1 (e.g., NA2-MP2A-NA1) yielded stable, sequence-verified cassettes, which were explored further.

### Antigen Expression is Governed by Cassette Architecture and Genomic Locus

Antigen expression from the candidate vaccines was assessed by Western blot to identify the cassette architecture that best achieved the expression objectives previously described: maximal, comparable expression of NA1 and NA2, alongside additional robust expression of M1. Four constructs were analysed: Biv-A, Biv-B, DC-Tri-A and Tri-A (Figure 2). A549 cells were transduced at an MOI of 50 and lysates harvested at 48 h; DBP, an adenoviral protein, served as a control for equivalent virus input, alongside ChAdOx2-GFP and cells-only controls.

**Figure 2.**
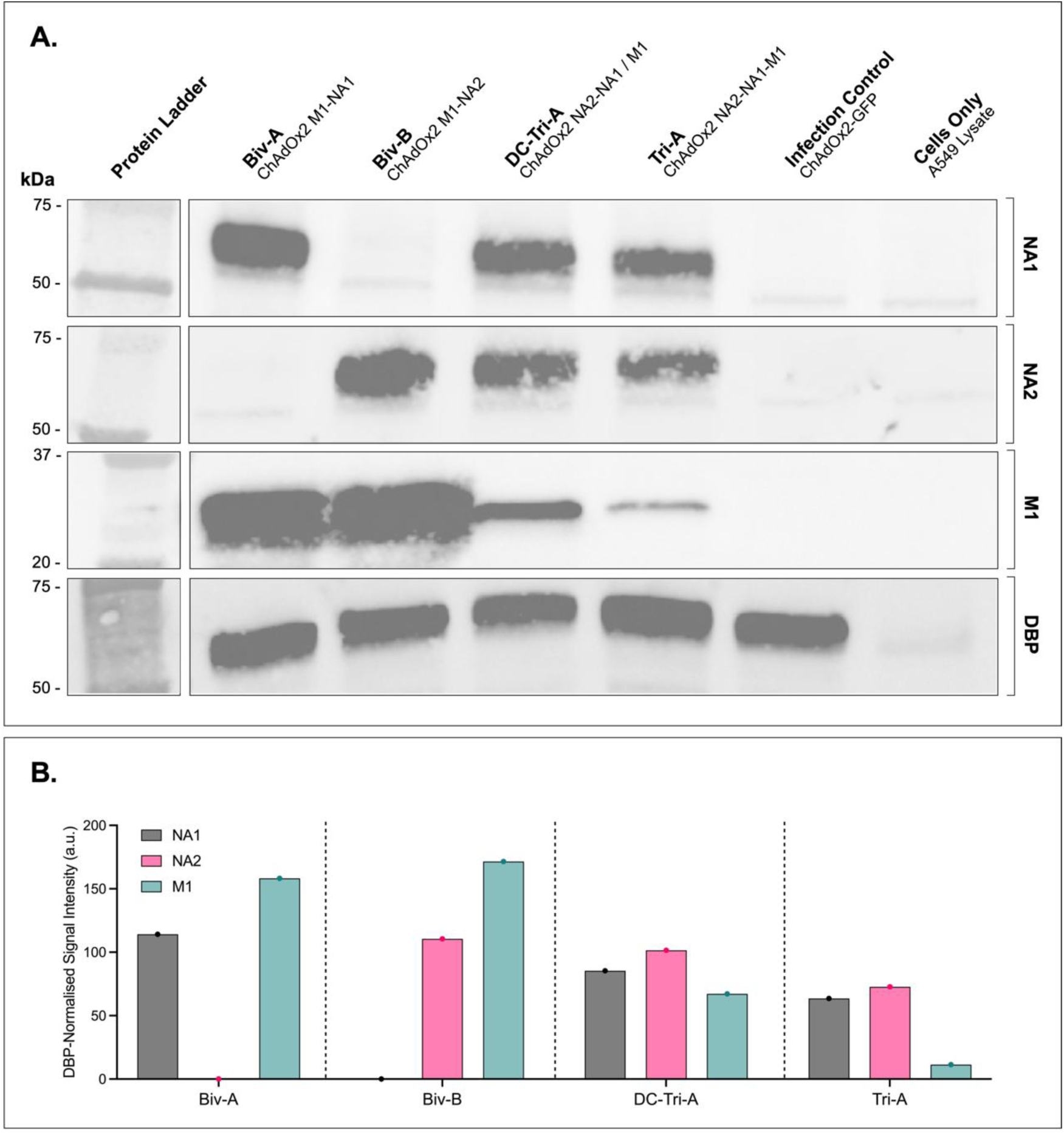
Antigen expression from bivalent and trivalent ChAdOx2 influenza vaccine constructs. **(A)** Western blot analysis of NA1, NA2 and M1 expression across the construct panel. A549 cells were transduced at an MOI of 50 and harvested 48 h post-transduction. Normalised total protein lysates were resolved by SDS-PAGE under reducing conditions and membranes probed for neuraminidase subtype 1 (NA1), neuraminidase subtype 2 (NA2), matrix protein 1 (M1), and the adenoviral DNA-binding protein (DBP; internal control for equivalent viral transduction). Constructs are: Biv-A (ChAdOx2 M1-NA1); Biv-B (ChAdOx2 M1-NA2); DC-Tri-A (ChAdOx2 NA2-NA1 / M1, dual-cassette); Tri-A (ChAdOx2 NA2-NA1-M1, single-cassette tricistronic); alongside a ChAdOx2-GFP infection control and an A549 lysate cells-only control. Antigen-specific bands were detected at the expected apparent molecular weights (NA1 ≈ 65 kDa; NA2 ≈ 60 kDa; M1 ≈ 28 kDa; DBP ≈ 72 kDa). No higher-molecular-weight species consistent with unprocessed polyprotein were detected, indicating efficient 2A-mediated co-translational separation. For each antigen, the full membrane region encompassing all detectable signal is shown; all lanes are presented without exclusion. **(B)** Semi-quantitative densitometry of antigen band intensity, performed in Fiji (ImageJ) and normalised to DBP to control for differences in viral transduction. Data are expressed as DBP-normalised signal intensity in arbitrary units (a.u.) and reflect intra-antigen comparisons only; cross-antigen comparisons (e.g. NA1 vs NA2 bar heights) are not quantitatively valid owing to antigen-specific differences in antibody affinity and detection efficiency. Bars are coloured by antigen: NA1, dark grey; NA2, pink; M1, teal.

Antigen-specific bands of the expected sizes were detected for NA1, NA2 and M1 across the constructs encoding each antigen, with no specific signal in the ChAdOx2-GFP or cells-only lanes (Figure 2A). No higher-molecular-weight species consistent with unprocessed polyprotein were observed, indicating efficient co-translational separation of the linked open reading frames by the GSG-modified MP2A and MT2A elements, validating the cassette designs. Relative expression was quantified by densitometry, and each antigen was normalised to DBP (Figure 2B). Because the antigen-specific antibodies differ in affinity and detection efficiency, comparisons were restricted to the same antigen across constructs; inter-antigen comparisons (e.g. NA1 versus NA2) are not quantitatively valid. The bivalent constructs therefore serve as per-antigen benchmarks: each expresses a single neuraminidase from a bicistronic E1 cassette, providing a reference level against which the corresponding antigen in the trivalent designs can be assessed. Balanced expression of the two neuraminidases in a trivalent construct is thus inferred from each retaining a level comparable to its respective bivalent benchmark, rather than from a direct comparison between NA1 and NA2.

The Tri-A construct revealed a clear positional gradient along the tricistronic ORF. NA2, in the proximal position, was expressed at a level comparable to the bicistronic E1 cassettes (Biv-B and DC-Tri-A). NA1, in the second position, was reduced approximately twofold, and the distal M1 by close to tenfold, despite identical promoter and genomic locus. This progressive attenuation is consistent with reduced ribosome processivity and co-translational drop-off across extended polycistronic transcripts (28, 29).

Distributing the antigens across two loci in the DC-Tri-A construct substantially improved M1 expression while largely retaining the neuraminidase expression levels relative to the bivalent vectors. NA2 expression from the bicistronic E1 cassette was maintained at a level comparable to Biv-B, while NA1 expression, although approximately 25% lower than in Biv-A, was substantially higher than in Tri-A, where the same antigen was attenuated approximately twofold by its internal position in the tricistronic ORF. The expression of M1, relocated to an independent E4 cassette, was restored to a clearly detectable level rather than the near-tenfold attenuation seen in Tri-A. M1 output from E4-located expression cassette was nonetheless lower, by approximately threefold, than M1 driven from the E1 cassettes in Biv-A and Biv-B, a reduction attributable to the combined effects of intrinsically lower transcriptional activity at the E4 locus, consistent with the established phenomenon of adenoviral left-end dominance (30–32), and the lower maximal output of the cSE3 promoter relative to lpCMV, documented in (25).

Collectively, these data demonstrate that cassette architecture and genomic locus are the principal determinants of antigen expression stoichiometry in this system. The DC-Tri-A trivalent construct gave the most favourable overall expression profile: NA2 expression was maintained at the level of its bivalent benchmark, NA1 was largely retained despite a modest reduction relative to Biv-A, and M1, the primary T-cell target, was expressed at a clearly detectable level, in contrast to the near-complete attenuation seen in Tri-A. These Western blot data are indicative of relative expression capacity but have limitations: they were generated in a single cell line, at a single timepoint, and cannot establish the absolute stoichiometry between the three antigens. Determining whether the DC-Tri-A architecture translates into balanced immunity therefore required a functional readout, in which antigen expression occurs in biologically relevant cells *in vivo* and the response to each antigen can be compared directly against its bivalent counterpart. DC-Tri-A was accordingly advanced to immunogenicity assessment in mice alongside the two bivalent constructs, Biv-A and Biv-B.

### The Dual-Cassette Trivalent Vaccine Elicits Broad Cellular and Humoral Immunity in Mice

The DC-Tri-A vaccine construct was evaluated *in vivo* against both bivalent vaccines; Biv-A and Biv-B, and a ChAdOx2-GFP control. Female BALB/c mice received a single intramuscular dose of 1 × 10⁸ IU, and spleens and serum were collected four weeks later (n = 5 per group; ChAdOx2-GFP, n = 3). Antigen-specific serum IgG was measured by endpoint ELISA against recombinant NA1, NA2 and M1 proteins, and cellular responses by IFN-γ ELISpot.

For NA1-specific serum IgG, all three vaccine groups raised titres significantly above the GFP control (p < 0.001 for each; Figure 3A). Biv-A and Biv-B generated comparable NA1 IgG titres, both significantly exceeding DC-Tri-A (p = 0.002 for each comparison). The comparable titres in Biv-A and Biv-B are notable given that Biv-B does not encode NA1: they indicate substantial cross-reactive recognition of NA1 epitopes by antibodies raised against NA2, and suggest that this NA2-to-NA1 cross-reactive response is of similar magnitude to the genuinely NA1-specific response elicited by Biv-A. The NA1-binding IgG detected in DC-Tri-A must be interpreted with the same caveat: since DC-Tri-A encodes both NA1 and NA2, its NA1 ELISA signal reflects a composite of truly NA1-specific antibodies and cross-reactive anti-NA2 antibodies, and cannot be attributed to NA1-directed immunity alone. The true NA1-specific humoral contribution in DC-Tri-A therefore remains unresolved by binding endpoint ELISA, and would require a further detection of antibodies with neuraminidase inhibition function to subtype-selective conditions to deconvolute. For NA2-specific IgG, Biv-B elicited the highest titres, significantly exceeding both DC-Tri-A (p = 0.017) and Biv-A (p < 0.001); DC-Tri-A in turn significantly exceeded Biv-A (p < 0.001), while Biv-A showed only minimal NA2 reactivity, indicating that the reciprocal NA1-to-NA2 cross-recognition was limited (Figure 3B). M1-specific IgG was raised significantly above control by all three M1-encoding vaccines (p < 0.001), with no significant differences among the vaccines, confirming that relocating M1 to the E4 locus in DC-Tri-A did not compromise its humoral immunogenicity (Figure 3C).

**Figure 3.**
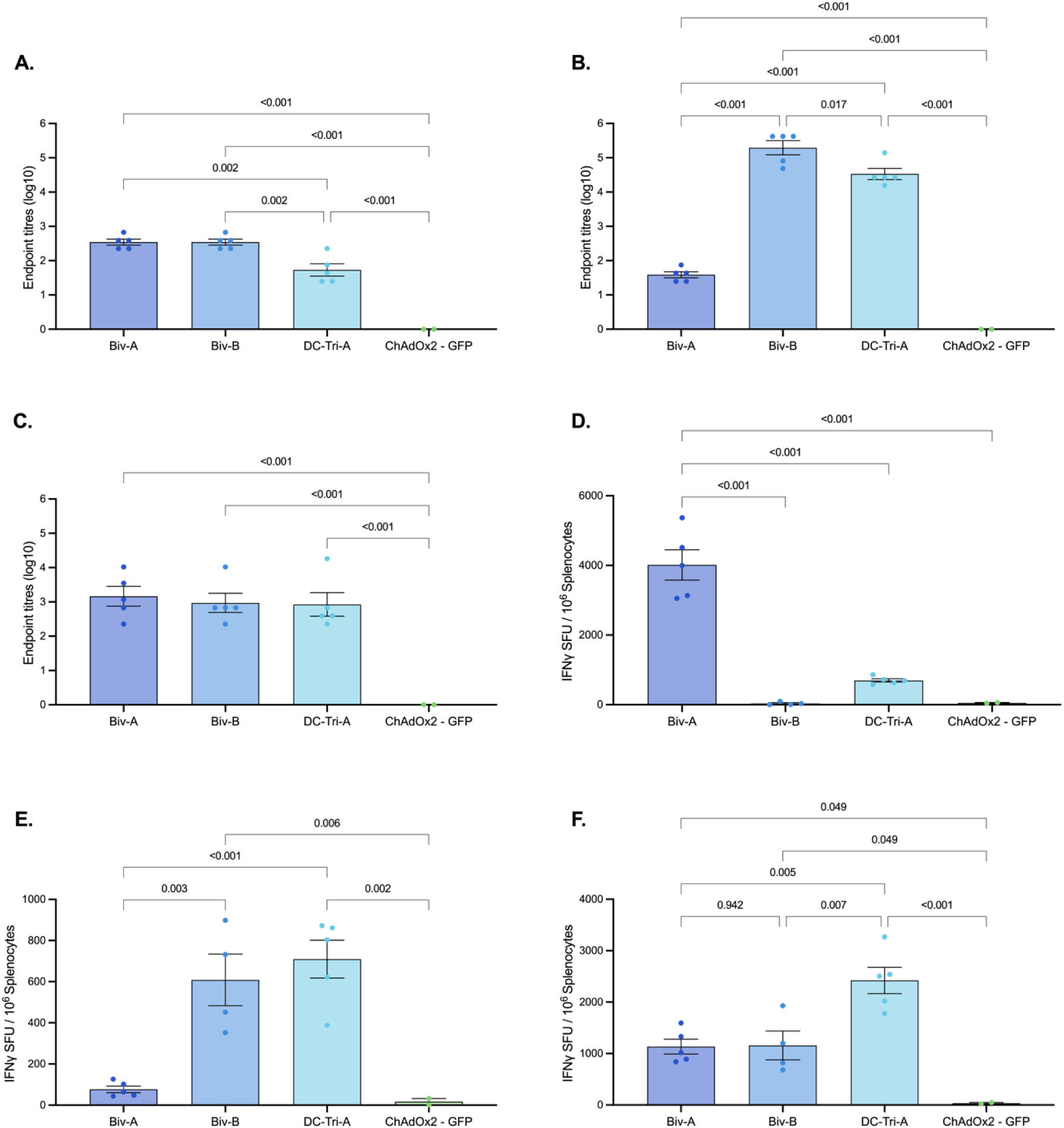
Cellular and humoral immunogenicity of bivalent and trivalent ChAdOx2 influenza vaccines in BALB/c mice. Female BALB/c mice (6–8 weeks; n = 5 per group, except ChAdOx2-GFP control, n = 3) received a single intramuscular dose of 1 × 10⁸ IU of Biv-A (ChAdOx2 M1-NA1), Biv-B (ChAdOx2 M1-NA2), or DC-Tri-A (ChAdOx2 NA2-NA1 / M1, dual-cassette); a ChAdOx2-GFP vector served as a negative control. Spleens and serum were harvested four weeks post-immunisation. **(A–C)** Antigen-specific serum IgG titres measured by endpoint ELISA using recombinant NA1 (A; A/human/Sydney/890/2023, H1N1), NA2 (B; A/human/Netherlands/00916/2023, H3N2) and M1 (C; A/swine/England/1353/2009, H1N1) proteins, expressed as log₁₀ endpoint dilution. **(D–F)** Antigen-specific IFN-γ ELISpot responses following ex vivo stimulation with overlapping peptide pools for NA1 (D), NA2 (E) and M1 (F), expressed as spot-forming units (SFU) per 10⁶ splenocytes. Each data point represents an individual animal; bars show group means ± SEM. Statistical comparisons were performed by one-way ANOVA with Holm–Šídák’s multiple-comparisons correction (GraphPad Prism v10.5); exact adjusted p-values are shown.

For NA1-specific cellular responses, Biv-A elicited the highest IFN-γ ELISpot response (mean ≈ 4,000 SFU per 10⁶ splenocytes; Figure 3D). DC-Tri-A induced a measurable but significantly attenuated NA1 response (≈ 700 SFU per 10⁶ splenocytes; p < 0.001 versus Biv-A), while Biv-B was indistinguishable from the ChAdOx2-GFP control, confirming strict antigen specificity in the T-cell compartment and the absence of cross-reactive cellular responses between neuraminidase subtypes. For NA2, DC-Tri-A gave the highest mean response (≈ 700 SFU per 10⁶ splenocytes), statistically comparable to Biv-B (≈ 600 SFU per 10⁶ splenocytes; p = 0.645); both NA2-encoding vaccines significantly exceeded Biv-A and the ChAdOx2-GFP control (Figure 3E). M1-specific cellular responses were significantly enhanced in DC-Tri-A relative to both bivalents (Figure 3F). All M1-encoding vaccines induced detectable IFN-γ responses, but DC-Tri-A gave the highest mean (≈ 2,400 SFU per 10⁶ splenocytes), significantly exceeding Biv-A and Biv-B (each ≈ 1,100 SFU per 10⁶ splenocytes; p = 0.007 and p = 0.005, respectively); the ChAdOx2-GFP control group showed responses at background levels. Interestingly, the enhanced M1 responses occurred despite M1 being expressed at lower steady-state levels from the E4 locus than from the bicistronic E1 cassettes of Biv-A and Biv-B *in vitro* (Figure 2), suggesting that in this context, the relationship between expression magnitude and immunogenicity is antigen-dependent: the attenuated NA1 cellular response tracked its reduced expression, whereas M1 drove its strongest cellular response from the lowest-expressing configuration.

Collectively, the DC-Tri-A vaccine construct achieved broad, multi-antigen immunogenicity from a single dose: NA2-specific responses comparable to Biv-B in both compartments, M1-specific cellular responses significantly exceeding both bivalents, and detectable NA1-specific immunity above background in both compartments. The NA1 immunogenicity, which showed the most pronounced attenuation relative to its bivalent benchmark in both expression and cellular immunogenicity, remains the principal target for further optimisation.

## Discussion

Distributing antigens across two genomic loci was the key design feature behind the final trivalent vector design. Encoding all three antigens in a single tricistronic E1 cassette (Tri-A) produced a clear positional gradient in expression: the proximal NA2 was expressed at levels comparable to the bicistronic constructs, the internally positioned NA1 was reduced approximately twofold, and the distal M1 by close to tenfold. Notably, no higher-molecular-weight species indicative of unprocessed polyprotein were detected in any construct, arguing against inefficient ribosomal skipping at the 2A elements as the cause. The attenuation is therefore more consistent with progressive loss of translating ribosomes along the transcript, through reduced reinitiation efficiency at successive 2A junctions and ribosome drop-off, than with a failure of the skipping event itself (28, 29). Two features of the data indicate that antigen position within the cassette is not the sole determinant of expression levels. First, the neuraminidases occupy the second position in the bivalent constructs yet are expressed at high levels, indicating that a single 2A junction is well tolerated and that appreciable attenuation emerges only once a second junction is introduced. Second, NA1 occupies the equivalent post-first-junction position in both Biv-A and Tri-A, yet is expressed approximately twofold lower in the latter. The distinguishing feature is the sequence upstream of it: in Biv-A, NA1 follows the comparatively short M1 coding sequence, whereas in Tri-A it follows the substantially longer NA2 sequence, placing it considerably further from the cap within a transcript that is longer overall. Distance from the 5′ end and total transcript length, rather than junction number alone, are therefore likely to contribute, although the present data cannot separate these variables and differences in transcript stability between the two cassettes cannot be excluded.

Two distinct constraints shaped the final construct panel. The first was a sequence-level constraint on clonability: cassettes placing NA1 in the first position within the polycistron (NA1-MP2A-NA2, and the corresponding tricistronic arrangement) could not be stably propagated, undergoing recurrent deletions within the NA2 coding sequence. This restricted the neuraminidase ordering within an expression cassette that could be taken forward. The second was a design constraint relating to the progressive expression attenuation within extended polycistrons described above, which the dual-locus approach was able to partially resolve. However, the M1 output from the cSE3-driven E4 cassette in DC-Tri-A was approximately threefold lower than M1 driven from the lpCMV E1 cassettes of the bivalent constructs, when compared in A549 cells. This can be potentially attributed to the combined effects of the lower transcriptional activity of expression cassettes inserted within the E4 locus, compared to the E1 equivalent, which has been documented in other adenoviral vector platforms (30–32), and the lower maximal output of the compact cSE3 promoter relative to lpCMV, previously described in (25). Genomic position of the expression cassette, cassette architecture, and the promoter choice, were the principal determinants of antigen expression stoichiometry in this system.

Notably, this reduction in steady-state expression did not translate into reduced immunogenicity. DC-Tri-A elicited the strongest M1-specific cellular response, significantly exceeding both bivalent comparators despite expressing M1 at a markedly lower level in the *in vitro* expression evaluation. M1-specific IgG titres were statistically indistinguishable across all three vaccines. This dissociation between *in vitro* expression magnitude and *in vivo* immunogenicity should be interpreted cautiously and not generalised beyond the specific promoter and locus combination examined here. One likely contributor is the mismatch between what the two assays measure. Western blot densitometry captures a single static snapshot of antigen abundance in transduced A549 cells at 48 hours, whereas the immunogenicity readout reflects the cumulative antigen exposure of the immune system across the four weeks between immunisation and analysis. A modest steady-state expression level *in vitro* does not necessarily preclude sufficient cumulative or appropriately timed antigen production *in vivo* to prime a robust T-cell response. Consistent with this, promoter identity has been shown to influence the kinetics of transgene expression following adenoviral delivery, with CMV-driven expression reportedly exhibiting an initial high-level burst that subsequently declines, in contrast to promoters producing a more sustained profile (33). Whether lpCMV- and cSE3-driven antigen expression follow different *in vivo* profiles in the present constructs has not been determined, and the precise expression kinetics of the semi-synthetic promoters remain uncharacterised (25); this is a hypothesis rather than an established mechanism. The well-documented immunodominance of the conserved M1 antigen is an independent and complementary explanation for the strength of the M1 response, and the two are not mutually exclusive.

The relationship between expression and immunogenicity was not uniform across antigens. *In vitro*, NA1 expression in DC-Tri-A was only approximately 25% lower than in Biv-A, yet the NA1-specific cellular response was reduced several-fold relative to the bivalent, with a smaller reduction also evident in NA1-binding IgG. Reduced antigen abundance is therefore unlikely to be a complete explanation for the attenuated NA1 response. Antigenic competition within the trivalent offers a plausible additional mechanism. In DC-Tri-A, NA1 is co-expressed with NA2 and M1 from a single vector meaning both neuraminidases are produced within the same transduced cell and likely processed and presented by the same antigen-presenting cells, together with M1 expressed from the second locus. Under these conditions, the three antigens compete for a finite antigen-processing and presentation capacity. Several features of the present data are consistent with competition disadvantaging NA1 specifically. The two neuraminidases are structurally homologous and, as the humoral data suggest, share cross-reactive epitopes; where two related antigens are presented simultaneously, immune responses may be preferentially directed towards the more immunogenic of the pair, with the weaker antigen effectively subordinated. Consistent with this, NA2 elicited both cellular and humoral responses in DC-Tri-A that matched or exceeded those of the NA2-containing bivalent vector (Biv-B). It should be emphasised that the present study was not designed to test antigenic competition, and the data cannot distinguish it from alternative explanations such as differences in antigen stability, processing efficiency, or the intrinsic immunogenicity of the two neuraminidase sequences, and discriminating between these possibilities would require dedicated experiments. Regardless of mechanism, NA1 immunogenicity remains a clear deficit in the DC-Tri-A design and the most obvious target for optimisation in future vaccine designs.

Antibody cross-reactivity between the two neuraminidase subtypes was detected, but its relative magnitude between subtypes cannot be determined from these data. The NA1 and NA2 ELISAs used different recombinant coating antigens and different positive-control reaction calibrators, so absolute titres are not quantitatively comparable across assays, and only within-assay comparisons between groups are valid. Within the NA1 assay, Biv-B, which does not encode NA1, raised NA1-binding titres statistically comparable to those elicited by the NA1-encoding Biv-A, indicating cross-reactive recognition of NA1 by antibodies raised against NA2. Within the NA2 assay, Biv-A likewise showed NA2 reactivity above control, confirming that cross-recognition occurs in both directions; whether it is of equivalent magnitude in each direction cannot be established here, since the higher overall NA2-specific titres elicited by the NA2-encoding vaccines mean that a cross-reactive response of comparable absolute magnitude would nonetheless appear proportionally smaller. No corresponding cross-reactivity was seen in the cellular compartment: Biv-B elicited no NA1-specific IFN-γ response above the GFP control. This cross-reactivity presents an important caveat for interpreting the NA-specific humoral responses from the DC-Tri-A construct. Because DC-Tri-A encodes both neuraminidases, its NA1-binding IgG signal likely reflects a composite of genuinely NA1-specific antibodies and cross-reactive antibodies raised against NA2, and cannot be attributed to NA1-directed immunity alone. Crucially, all antibody data reported here are semi-quantitative endpoint-titre binding measurements. Endpoint ELISA does not measure neuraminidase inhibition, and it cannot distinguish antibodies that bind an antigen from those that inhibit its enzymatic activity. Whether the cross-reactive NA1-binding antibodies detected in NA2-immunised animals possess any functional anti-N1 activity therefore remains an open question, and one that cannot be resolved by the data presented here.

The objective of the present study was to design and evaluate a viable trivalent architecture through comparative expression analysis, and to establish whether the selected design elicits responses to all three antigens *in vivo*; its scope reflects that purpose. Immunogenicity was assessed for the lead trivalent construct alongside its bivalent comparators in mice, a well-established model for comparing antigen-specific responses between constructs, following a single intramuscular dose with readouts at four weeks; evaluation of prime-boost regimens, aerosol delivery and protective efficacy is the subject of planned studies in pigs. The humoral analysis reports antigen binding rather than neuraminidase inhibition, so the functional quality of the antibody responses, and of the inter-subtype cross-reactivity in particular, remains to be established. Densitometric comparisons were made within each antigen rather than between antigens, since the antigen-specific antibodies differ in affinity and detection efficiency; consequently these data describe how each antigen’s expression varies with cassette design, but not the absolute stoichiometry between NA1, NA2 and M1 within a construct. Finally, the lower *in vitro* transcriptional output of the E4 locus sets a practical ceiling on expression from the second cassette, and alternative designs to address this are currently being explored.

Following directly from the preliminary immunological studies described here it is planned to evaluate the trivalent vaccine candidate in a porcine influenza model as part of a larger investigation to develop broadly protective influenza A vaccines with transmission blocking efficacy. Pigs are a natural host for influenza A virus and the model in which the antecedent ChAdOx2 vaccines encoding M1, NP and NA2 were shown to be immunogenic and protective (17, 18). The Biv-A, Biv-B and DC-Tri-A vaccines will be assessed in pH1N1 pre-exposed pigs, building directly on the previously published immunogenicity and protection data in that system. This will include aerosol immunisation, assessment of systemic and respiratory tract T-cell and antibody responses, and challenge with a heterologous influenza virus to evaluate cross-protection conferred by the addition of NA1.

## Conclusions

This study demonstrates that a first-generation ChAdOx2 trivalent adenoviral vaccine encoding two neuraminidase subtypes and M1 can be engineered using dual-locus antigen distribution within the payload constraints of the platform. The central design challenge, the progressive loss of expression from the most distal coding sequence when three antigens are encoded in a single polycistronic cassette, was overcome by relocating the third antigen to an independent cassette at a second genomic locus. In the configuration tested, in which M1 occupied the distal position of the tricistronic cassette, moving M1 to the E4 locus restored its expression to a clearly detectable level while maintaining expression of both neuraminidases at E1. The resulting lead construct, DC-Tri-A, elicited NA2- and M1-specific cellular and humoral responses in mice that matched or exceeded those of the corresponding bivalent vaccines. NA1-specific immunity, although detectable in both the cellular and humoral responses, was attenuated and remains the principal target for further optimisation. Together, these findings establish dual-locus antigen distribution as a viable strategy for multi-antigen adenoviral vaccine design and provide the basis for evaluation of this trivalent influenza vaccine in the porcine challenge model.

## Declarations

### Ethics approval and consent to participate

The animal scientific procedures included in this study were approved by the University of Oxford Animal care and Ethical Review committee, which follow the terms of the UK Home Office Animals (Scientific Procedures) Act 1986, under the project licence number PP2352929, granted on 12 September 2022.

### Consent for publication

Not applicable.

### Availability of data and materials

The datasets used and/or analysed during the current study are available from the corresponding author on reasonable request.

### Competing interests

MH, SJM, and SCG are named inventors on the patent application covering the semi-synthetic promoters mentioned here. SJM and SCG are named inventors on the patent covering the ChAdOx2 vector. SCG is a co-founder of Barinthus Biotherapeutics, formerly Vaccitech, and is named as an inventor on patents covering the use of adenoviral-vectored vaccines. The remaining authors declare that the research was conducted in the absence of any commercial or financial relationships that could be construed as a potential conflict of interest.

### Funding

This research was funded by Flu Lab, under the program: Development of a broadly protective influenza vaccine with transmission blocking efficacy, and by the Calleva Foundation. Through grants and investments, Flu Lab supports efforts to advance innovative approaches for the prevention and treatment of influenza.

### Authors’ contributions

MH, BD, SJM and SCG conceived and designed the study. MH and SJM designed and generated the vaccine constructs and performed the expression analyses. BD, MU and RB performed the animal and immunological experiments. MH, BD, MU, DMJ and SJM analysed and interpreted the data. SCG acquired funding for the study. BD, SJM and SCG supervised the work and provided project administration. MH, BD, MU, DMJ and SJM drafted the manuscript, and BD, DMJ, SJM and SCG reviewed and edited it. All authors read and approved the final manuscript.

## Acknowledgements

We would like to thank the Viral Vector Core Facility at the Pandemic Sciences Institute, University of Oxford, for supplying the ChAdOx2 vectors used in the animal experiments. We are grateful to Sophie Jegouic Goodall for technical assistance and scientific advice regarding the comparative *in vitro* expression studies. We extend our gratitude to Nicola Lewis and Alex Byrne at the Worldwide Influenza Centre, Francis Crick Institute, for providing the neuraminidase sequences used in the ChAdOx2 vaccine constructs described here. Finally, we would like to thank the Biomedical Services staff at the University of Oxford for their excellent animal husbandry and dedicated support in maintaining the highest standards of animal welfare throughout the study.

## List of Abbreviations

2A: Ribosomal-skipping 2A peptide
ACK: Ammonium-chloride-potassium (lysis buffer)
AP: Alkaline phosphatase
ARRIVE: Animal Research: Reporting of In Vivo Experiments
ATCC: American Type Culture Collection
a.u.: Arbitrary units
AWERB: Animal Welfare and Ethical Review Board
BAC: Bacterial artificial chromosome
BCA: Bicinchoninic acid
bGH: Bovine growth hormone (polyadenylation signal)
ccdB: Control of cell death B (negative-selection gene)
CDS: Coding sequence
ChAd68: Chimpanzee adenovirus 68
ChAdOx1: Chimpanzee Adenovirus Oxford 1
ChAdOx2: Chimpanzee Adenovirus Oxford 2
CMV: Cytomegalovirus
cSE3: Compact semi-synthetic promoter 3
DBP: (Adenoviral) DNA-binding protein
DEST: Gateway® destination (module)
ELISA: Enzyme-linked immunosorbent assay
ELISpot: Enzyme-linked immunosorbent spot assay
F2A: Foot-and-mouth disease virus 2A peptide
FCS: Fetal calf serum
FMDV: Foot-and-mouth disease virus
GFP: Green fluorescent protein
GSG: Gly-Ser-Gly (linker)
HA: Haemagglutinin
HRP: Horseradish peroxidase
IFN-γ: Interferon gamma
IgG: Immunoglobulin G
IRES: Internal ribosome entry site
ITR: Inverted terminal repeat (L-ITR, left; R-ITR, right)
IU: Infectious units
lpCMV: Long CMV promoter (with intron A)
M1: Matrix protein 1
α-MEM: Alpha minimum essential medium
MOI: Multiplicity of infection
MP2A: Modified porcine teschovirus-1 2A peptide
MT2A: Modified Thosea asigna virus 2A peptide
MVA: Modified Vaccinia Ankara
NA: Neuraminidase
NA1: Neuraminidase 1
NA2: Neuraminidase 2
NP: Nucleoprotein
ORF: Open reading frame
PBS: Phosphate-buffered saline
PBS-T: PBS with Tween-20
pH1N1: Pandemic H1N1 influenza A virus
PMA: Phorbol 12-myristate 13-acetate
pNPP: p-Nitrophenyl phosphate disodium salt
polyA: Polyadenylation (signal)
SDS-PAGE: Sodium dodecyl sulfate polyacrylamide gel electrophoresis
SEM: Standard error of the mean
SFU: Spot-forming units
SV40: Simian virus 40 (polyadenylation signal)
WT: AdV Wild-type adenovirus
ψ: Packaging signal

